# Shared circuit modules drive feeding avoidance

**DOI:** 10.64898/2026.12.05.771458

**Authors:** Gina Pontes, Gladys Leitch, Silvina Belliard, Madelein S. M. Ortiz, Philip Shiu, Gabriella R. Sterne

## Abstract

Animals use taste to identify nutrients while avoiding potentially harmful compounds. Though the sensory cells that detect aversive tastants are well characterized, how their signals are processed by central neural circuits to suppress feeding remains poorly understood. Combining connectome-based modeling, calcium imaging, precise genetic tools, and behavior studies in *Drosophila melanogaster*, we identify two gustatory interneurons, Glider and Mime, as key components of feeding avoidance circuits. Each neuron’s taste response profile predicts its behavioral requirement: both Glider and Mime respond to and are required for avoidance of bitter and glutamate, while Glider alone responds to and is required for avoidance of high salt. Further, optogenetic activation of either cell type is sufficient to suppress feeding initiation to sugar. However, distinct circuit architectures underlie Glider versus Mime’s contributions to aversive behavior. Glider is a GABAergic interneuron that is reciprocally connected with aversive gustatory receptor neurons, and its activation suppresses their activity, supporting a recurrent inhibitory feedback mechanism. In contrast, Mime is a cholinergic interneuron that relays aversive taste signals to downstream interneurons. Although bitter detection suppresses appetitive taste processing at several levels, we detected no reciprocal suppression of aversive circuit responses by sugar taste detection at the level of Glider and Mime. Together, our findings reveal a modular organization of aversive taste circuits in which overlapping circuit modules are flexibly reused to tune feeding avoidance of multiple aversive tastants.

## Introduction

To survive, animals must find and ingest helpful substances while avoiding noxious ones. The sense of taste is critical for this task, enabling animals to evaluate the type and quality of potential food sources and reject those that may be harmful. Many noxious compounds are perceived as bitter, too salty, or too sour, and their detection by the gustatory system triggers immediate cessation of feeding. However, how aversive gustatory signals are processed by central neural circuits to trigger feeding avoidance remains poorly understood.

Animals from invertebrates to humans use analogous strategies to detect taste compounds and evaluate nutrient needs (Liman et al., 2014; Mahishi et al., 2024; Scott, 2018; Yarmolinsky et al., 2009). Despite diverging ∼500 million years ago (Shubin et al., 1997), both *Drosophila melanogaster* and mammals detect a limited number of largely conserved taste modalities, including sugar, water, bitter, amino acids, and salt to guide feeding decisions (Yarmolinsky et al., 2009). Further, water, sugar, and low salt are appetitive and promote feeding, while bitter and high salt are aversive and drive avoidance (Marella et al., 2006; Scott, 2018; Zhang et al., 2013). The systems that regulate food intake in flies also share remarkable similarities with those of vertebrates. Like mammals, flies monitor internal energy balance via an interconnected system of organs, including the fat body (analogous to the vertebrate liver and adipose tissue), gut, and nervous system. Most hormones used to signal hunger and satiety have analogs in both vertebrates and flies, including cholecystokinin (Drosulfakinin), glucagon (adipokinetic hormone), neuropeptide Y (neuropeptide F), insulin (*Drosophila* insulin-like peptides), and leptin (Unpaired 2), while other signals, like serotonin, are directly conserved (Kim and Rulifson, 2004; Mahishi et al., 2024; Nässel and Zandawala, 2019; Rajan and Perrimon, 2012; Rulifson et al., 2002). Given these similarities in how tastes are perceived and how feeding is regulated across animals, studying taste processing and feeding decisions in the less numerically complex fly brain can reveal fundamental principles that operate across species.

Comprising ∼160,000 neurons (Dorkenwald et al., 2024), the relatively compact *D. melanogaster* brain offers a powerful genetic toolbox along with sophisticated connectomic and behavioral analyses that can be leveraged to provide circuit-level insight into how aversive tastes are processed to drive feeding avoidance (Jenett et al., 2012; Luan et al., 2006; Meissner et al., 2024; Sterne et al., 2021). Flies detect tastants using gustatory receptors expressed in gustatory receptor neurons (GRNs) that are housed within gustatory bristles located on the internal and external mouthparts, legs, and wings (Cameron et al., 2010; Dahanukar et al., 2007; Ganguly et al., 2017; Jaeger et al., 2018; Stocker, 1994; Weiss et al., 2011; Zhang et al., 2013). GRNs located on the external mouthparts, also known as the proboscis labellum, project their axons into the brainstem-like primary taste and feeding region of the brain, the subesophageal zone (SEZ) (Thorne et al., 2004; Wang et al., 2004). There, GRNs for different taste modalities synapse in distinct yet proximal anatomical zones (Miyazaki and Ito, 2010; Wang et al., 2004). Further, the dendrites of motor neurons that control movements of the proboscis and pumping of food into the esophagus are also found in the SEZ, suggesting local circuitry for feeding (Gordon and Scott, 2009; Manzo et al., 2012; McKellar et al., 2020). Indeed, previous studies have functionally mapped full sensorimotor paths within the SEZ that translate detection of appetitive tastes, including sugar, water, and protein, into feeding initiation (i.e. the proboscis extension response) and swallowing (Shiu et al., 2022; Tastekin et al., 2025).

In contrast, neural circuits that transform aversive taste detection into feeding avoidance remain relatively unknown. The recent completion of several whole brain adult *D. melanogaster* connectomes has provided the opportunity to anatomically map neural circuits downstream of GRNs (Bates et al., 2026; Berg et al., 2026; Dorkenwald et al., 2024). These detailed, synaptic-resolution circuit maps enable predictions about how taste detection engages downstream circuits and the neural mechanisms by which taste controls feeding. Connectome-based modeling predicts that the neurons activated by appetitive versus aversive taste modalities are largely distinct, though some neurons may be shared across tastants with the same valence (Shiu et al., 2024). In keeping with this idea, neurons predicted to be activated by detection of water and detection of sugar have been experimentally shown to be required for feeding initiation in response to both tastants (Shiu et al., 2024). Likewise, modeling predicts some overlap between neurons responding to aversive taste detection. Further, connectomic analysis and modeling predict that aversive taste modalities shut down feeding by inhibiting the circuits that respond to appetitive tastants (Jacobs et al., 2024; Shiu et al., 2024, 2022). The same principle has been observed in mammalian taste circuits, where feedback from higher-order bitter centers in the taste cortex and amygdala suppresses sweet taste responses in the brainstem (Jin et al., 2021).

These observations raise the possibility that distinct aversive tastants might recruit shared circuit paths that inhibit appetitive circuits to produce feeding avoidance. However, the cellular topology of central circuits that process aversive taste information to suppress feeding remains unclear, obscuring the logic of how they process taste information and block feeding behavior. Here, we combine connectome-based circuit analysis, functional imaging, precise genetic tools, and behavioral assays to identify and functionally characterize two neural circuit modules that mediate feeding avoidance of multiple aversive tastants. We find that distinct aversive taste modalities engage partially overlapping circuit modules, including: (1) a recurrent inhibitory module that feeds back onto aversive GRNs and (2) a feedforward excitatory module that relays aversive signals to downstream circuit paths. Further, while bitter taste detection suppresses appetitive taste responses at the receptor, sensory neuron, and circuit levels (Chu et al., 2014; French et al., 2015; Jeong et al., 2013; Shiu et al., 2022), whether appetitive taste detection reciprocally influences aversive circuits has remained unknown. Identification of interneurons within the feeding avoidance circuit enabled us to address this question, and we found that strong sweet tastes do not alter the magnitude of responses to bitter tastes early in the aversive circuit. Together, these studies reveal a modular organization of aversive taste circuits in which shared circuit elements are flexibly engaged by distinct aversive tastants while preserving modality-specific behavioral responses. This organization may allow flies to tune the strength with which they avoid different aversive tastants while reducing circuit redundancy. This work provides mechanistic insight into how feeding decisions are made at the circuit level and begins to hint at fundamental principles of taste processing that might operate across species.

## Results

### Modeling identifies two cell types that respond to aversive tastants

To investigate the functional organization of aversive taste circuits, we focused on neuronal cell types that were predicted to respond to bitter taste stimuli using connectome-based circuit modeling (Shiu et al., 2024). We then employed the split-GAL4 method to gain genetic access to two of the top candidates, including cell types we named “Glider” and “Mime” (Fig. 1A and B). The Glider cell type encompasses a single bilateral pair of SEZ interneurons, while the Mime cell type includes ∼8 bilateral pairs of interneurons in the SEZ; both cell types receive direct synaptic input from bitter GRNs. We previously created a split-GAL4 for Mime (Sterne et al., 2021), and we designed a new split-GAL4 that provides precise access to Glider (Fig. 1C and D).

**Figure 1.**
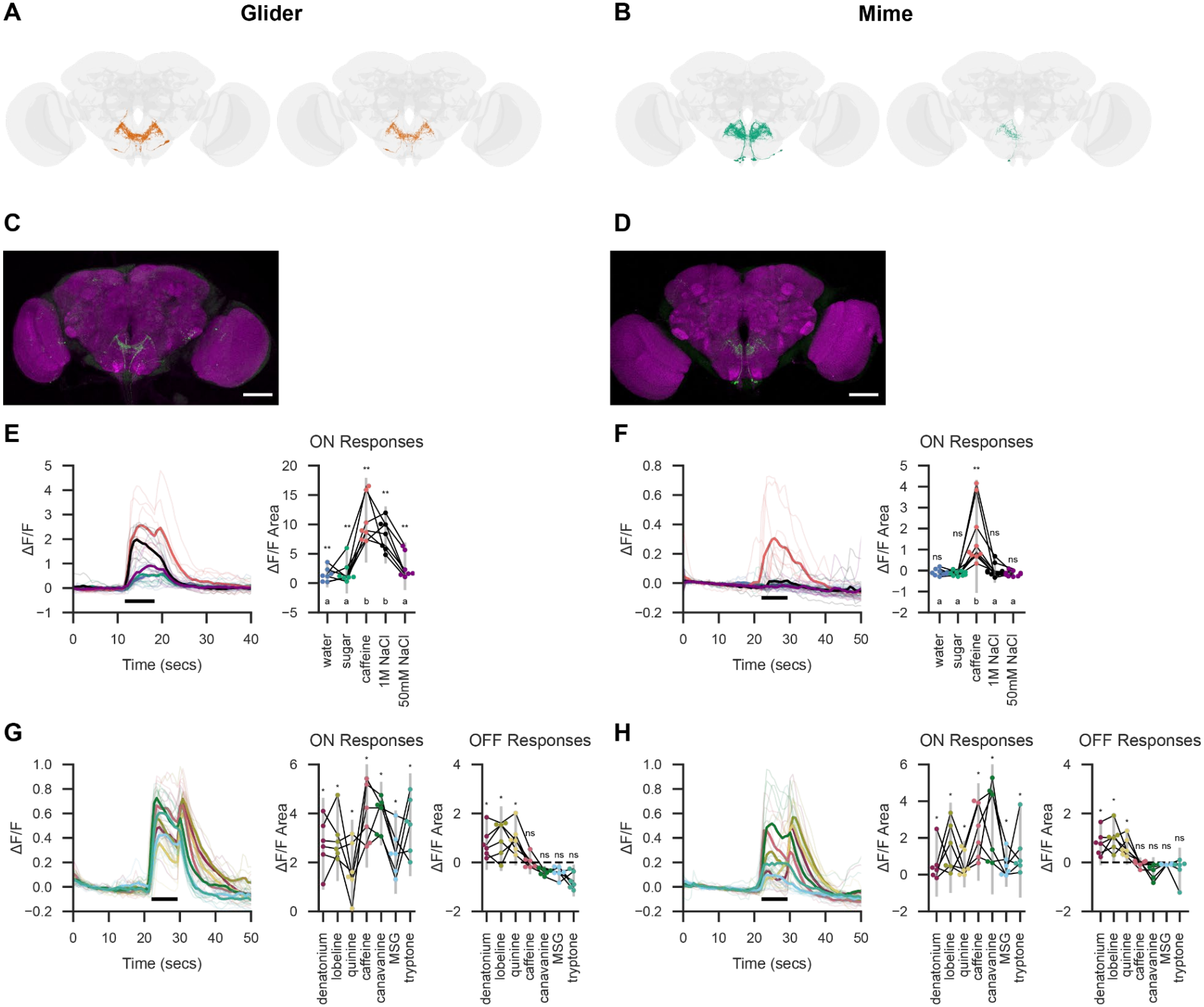
Glider and Mime respond to aversive taste detection. (A and B) Glider (red-orange, A) and Mime (green, B) cell type morphologies in the FAFB connectome. Overall cell type (left) versus representative single neuron morphology (right) visualized in the 2018F template space (grey). (C and D) Glider (C) and Mime (SS47275, D) split-GAL4 expression patterns: UAS-CsChrimson (green) and neuropil (nc82, fuchsia). Scale bar is 50 μm. (E-H) Glider (E and G) and Mime (F and H) calcium responses to taste stimulation of the proboscis labellum (thick black bar) in fed flies. Average (thick traces) and individual (thin traces) fluorescence responses are shown on the left (ΔF/F), while ΔF/F area under the curve during taste stimulation (ON Responses) and (G and H) following taste stimulus removal (OFF Responses) are quantified on the right. Thin black lines indicate sample pairing. n = 6-9 flies per panel. Quade post hoc with Holm adjustment for multiple comparisons, a, b. One-sided one-sample Wilcoxon signed-rank test, ns p > 0.05, *p ≤ 0.05, **p ≤ 0.01.

We first asked if Glider and Mime respond to bitter tastants as predicted by modeling. We expressed a genetically encoded calcium indicator, GCaMP6s, in Glider or Mime using their respective split-GAL4s. We then assessed their calcium activity *in vivo* when water, sugar, bitter (caffeine), low salt, or high salt tastants were applied to the proboscis labellum. As predicted, both Glider and Mime responded robustly to a bitter solution (100 mM caffeine) (Fig. 1 E and F). However, the responses of Glider and Mime to other taste stimuli differed. Glider displayed weak but significant responses to water, sugar, and low salt solutions, and strong responses to high salt in addition to bitter (Fig. 1E). Mime, in contrast, lacked significant responses to water, sugar, low salt, and high salt and only responded to bitter out of the tastants tested (Fig. 1F). Mime’s response profile corroborates a recent study demonstrating that Mime responds to bitter but not to water or sugar tastants (Jacobs et al., 2024). Thus, connectome-based modeling successfully identified two bitter-responsive neuronal cell types.

Previous studies identified four classes of bitter GRNs, some of which display broad and some of which display narrow response profiles to bitter tastants (Delventhal and Carlson, 2016; Dweck and Carlson, 2020; Weiss et al., 2011). Do Glider and Mime respond broadly or specifically to bitter taste compounds? To investigate this, we tested Glider and Mime’s calcium responses to a panel of bitter tastants. Beyond caffeine, both Glider and Mime responded significantly during denatonium, lobeline, quinine, and L-canavanine stimulation of the proboscis labellum, suggesting that both interneurons are broadly tuned to bitter taste compounds (Fig. 1 G and H “ON Responses”). In addition to responding during a bitter stimulus, bitter GRNs respond to the removal of a bitter stimulus, termed an OFF response (Devineni et al., 2021).

Previous studies reveal that OFF responses generated in bitter GRNs are propagated to bitter-responsive neurons, including Mime (Devineni et al., 2021; Jacobs et al., 2024). Bitter GRNs have OFF responses to denatonium, lobeline, and quinine but little to no OFF responses to either caffeine or L-canavanine (Devineni et al., 2021). To ask if the pattern of bitter GRN OFF responses is preserved in Glider and Mime, we quantified their OFF responses to each of our panel of bitter tastants. Like bitter GRNs, both Glider and Mime had significant OFF responses to denatonium, lobeline, and quinine, but lacked significant OFF responses to caffeine or L-canavanine (Fig. 1G and H, “OFF Responses”). Thus, both the pattern and profile of OFF responses generated in bitter GRNs are propagated to each of these broadly bitter-responsive interneurons.

Connectome-based modeling predicted some overlap between neurons activated by two distinct aversive taste modalities, bitter and glutamate (Shiu et al., 2024). While bitter taste detection has long been known to drive feeding avoidance, glutamate taste detection has only recently been shown to suppress feeding in flies via activation of Ir94e-expressing GRNs (Guillemin et al., 2024). Modeling predicted that both Glider and Mime would also respond to activation of Ir94e GRNs, leading us to ask if these cell types respond to the taste of glutamate. We assessed calcium responses of Glider or Mime to labellar stimulation with two glutamate-containing compounds, monosodium glutamate (MSG) and tryptone. Consistent with model predictions, Glider and Mime each responded to both MSG and tryptone with significant ON responses (Fig. 1 G and H). OFF responses to glutamate tastants were not detected in Glider or Mime. In summary, both Glider and Mime respond strongly and broadly to bitter and glutamate taste detection, but only Glider responds to high salt tastants. Taken together, our imaging studies identify two interneurons that each respond to multiple aversive tastants, albeit with distinct response profiles.

### Glider and Mime are required for feeding avoidance of aversive tastants

The addition of aversive taste compounds to an otherwise appetitive sucrose solution decreases the probability of feeding initiation (i.e. proboscis extension response (PER)) (Fig. 2A), with increasing concentrations of bitter, glutamate, or high salt driving stronger feeding avoidance (Fig. 2B) (Jaeger et al., 2018). Since Glider and Mime respond to aversive tastants, we hypothesized that they might be necessary for feeding avoidance. To test this, we individually silenced each cell type by knocking down *nSynaptobrevin* (UAS-nSyb RNAi) and assessed rates of feeding initiation to sugar-bitter, sugar-glutamate, and sugar-high salt mixtures. Notably, silencing either Glider or Mime significantly impaired bitter and glutamate feeding avoidance, increasing feeding initiation to sugar-bitter (caffeine) and sugar-glutamate (MSG) as compared to controls (Fig. 2C and D). This requirement was general for bitter and glutamate as Glider and Mime silencing also impaired feeding avoidance of a variety of bitter compounds (caffeine, denatonium, quinine, lobeline, and L-canavanine) and tryptone (Fig. S1A-E). However, while silencing Glider impaired feeding avoidance of sugar-high salt, silencing Mime did not (Fig. 2E). This result is in line with our observation that Glider, and not Mime, responds to high salt taste detection (Fig. 1E and F). To rule out the possibility that Glider or Mime silencing enhances feeding initiation generally rather than specifically impairing feeding avoidance, we silenced each neuron and assessed feeding initiation to sugar, water, or low salt. Silencing Glider or Mime led to no detectable differences in rates of feeding initiation to these appetitive tastants (Fig. 2F and Fig. S1F and G). Together, our results demonstrate that Glider and Mime are broadly required for feeding avoidance of bitter and glutamate tastants, while Glider is further required for avoidance of a third aversive modality, high salt.

**Figure 2.**
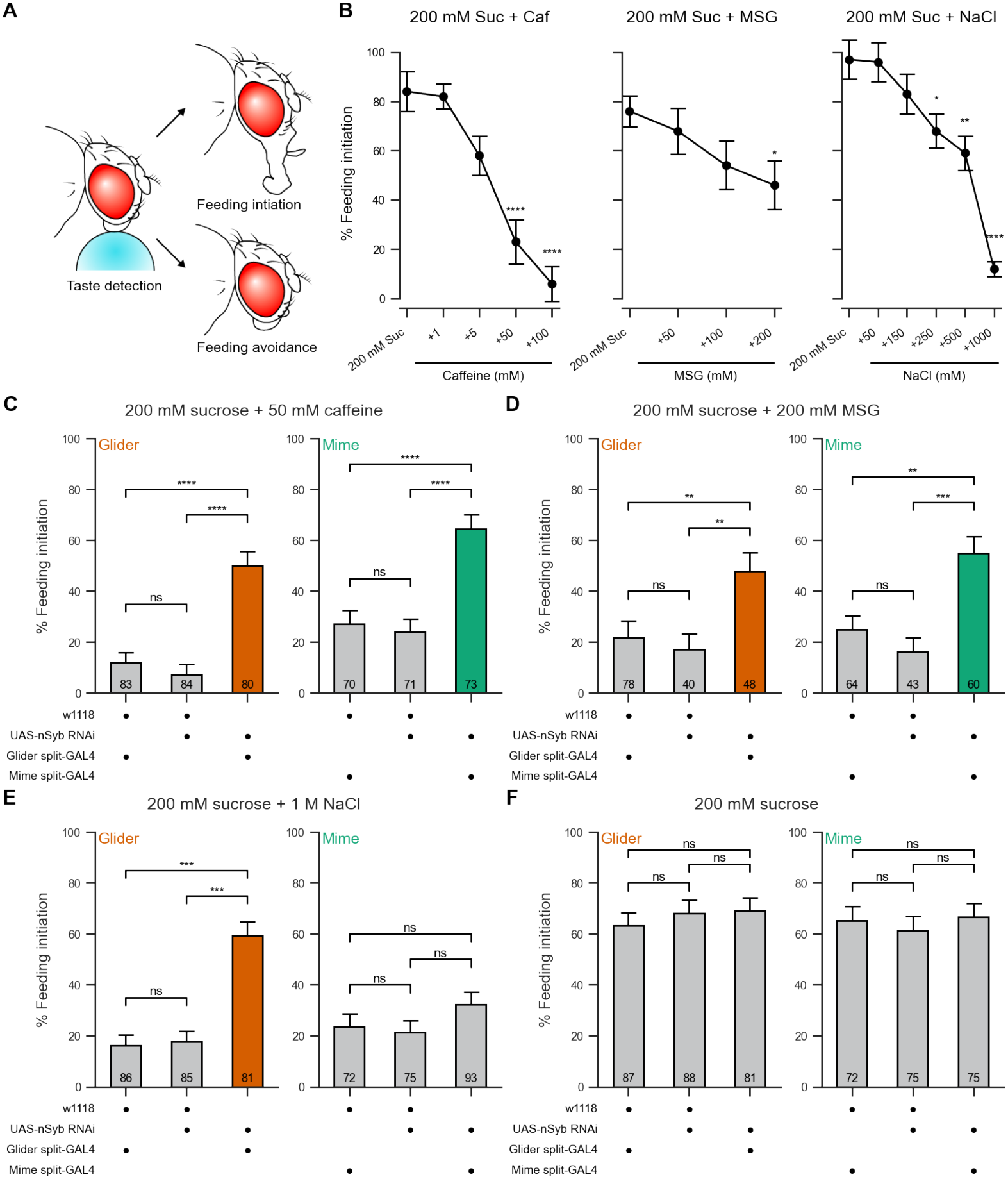
Glider and Mime are required for feeding avoidance of aversive tastants. (A) Schematic representation of the behavioral responses to taste detection, illustrating the distinction between feeding initiation and feeding avoidance. (B) Dose-dependent effects of caffeine, monosodium glutamate (MSG), and NaCl mixed with 200 mM sucrose on feeding initiation in fed w^1118^ flies. Increasing concentrations of caffeine, MSG, and NaCl progressively reduced feeding initiation and increased feeding avoidance. n = 26-31 flies per condition. (C–F) Feeding initiation in response to 200 mM sucrose supplemented with 50 mM caffeine (C), 200 mM MSG (D), or 1 M NaCl (E), and to 200 mM sucrose alone (F). For each condition, the first two bars represent the respective genetic controls, whereas the third bar represents flies expressing UAS-nSyb-RNAi to silence synaptic transmission in the indicated neurons. The left and right graphs show the results obtained following silencing of Glider and Mime neurons, respectively. Silencing synaptic transmission in Glider or Mime neurons impairs feeding avoidance of caffeine and MSG, whereas only Glider silencing impairs high NaCl avoidance. Neither manipulation significantly affected feeding initiation in response to sucrose alone. Black number inside each bar indicates n per condition. Data are presented as mean ± (SEM). Fisher’s Exact Tests, ns p>0.05; *p ≤ 0.05; **p ≤ 0.01; ***p ≤ 0.001; ****p ≤ 0.0001.

### Glider and Mime are sufficient to evoke feeding avoidance

Glider and Mime respond to and are required for feeding avoidance of bitter and glutamate, leading us to hypothesize that both interneurons are components of feeding avoidance circuitry. If this were true, activation of either cell type should be sufficient to evoke feeding avoidance behavior. We tested this by expressing a red-shifted cation channelrhodopsin, CsChrimson (Klapoetke et al., 2014), in Glider or Mime using split-GAL4s, enabling us to acutely activate each cell type with red light. Activation of Glider or Mime significantly reduced feeding initiation to sucrose as compared to controls (Fig. 3A). However, this suppression was specific to sucrose, as Glider or Mime activation did not significantly reduce feeding initiation to water in thirsty flies or low salt in salt-deprived flies (Fig. 3 B and C). In contrast, optogenetic activation of bitter GRNs was sufficient to suppress feeding initiation to water and low salt under the same conditions (Fig. S2A and B). While it is possible that the impacts of Glider and Mime activation on feeding initiation to water and low salt are too subtle to detect with this assay or that our stimulation paradigm is not sufficient to emulate naturalistic neural activity, these results suggest that activation of Glider or Mime is sufficient for feeding avoidance specifically of sugar, but not of water or low salt. Together, our studies identify the Glider and Mime cell types as key nodes within feeding avoidance circuitry.

**Figure 3.**
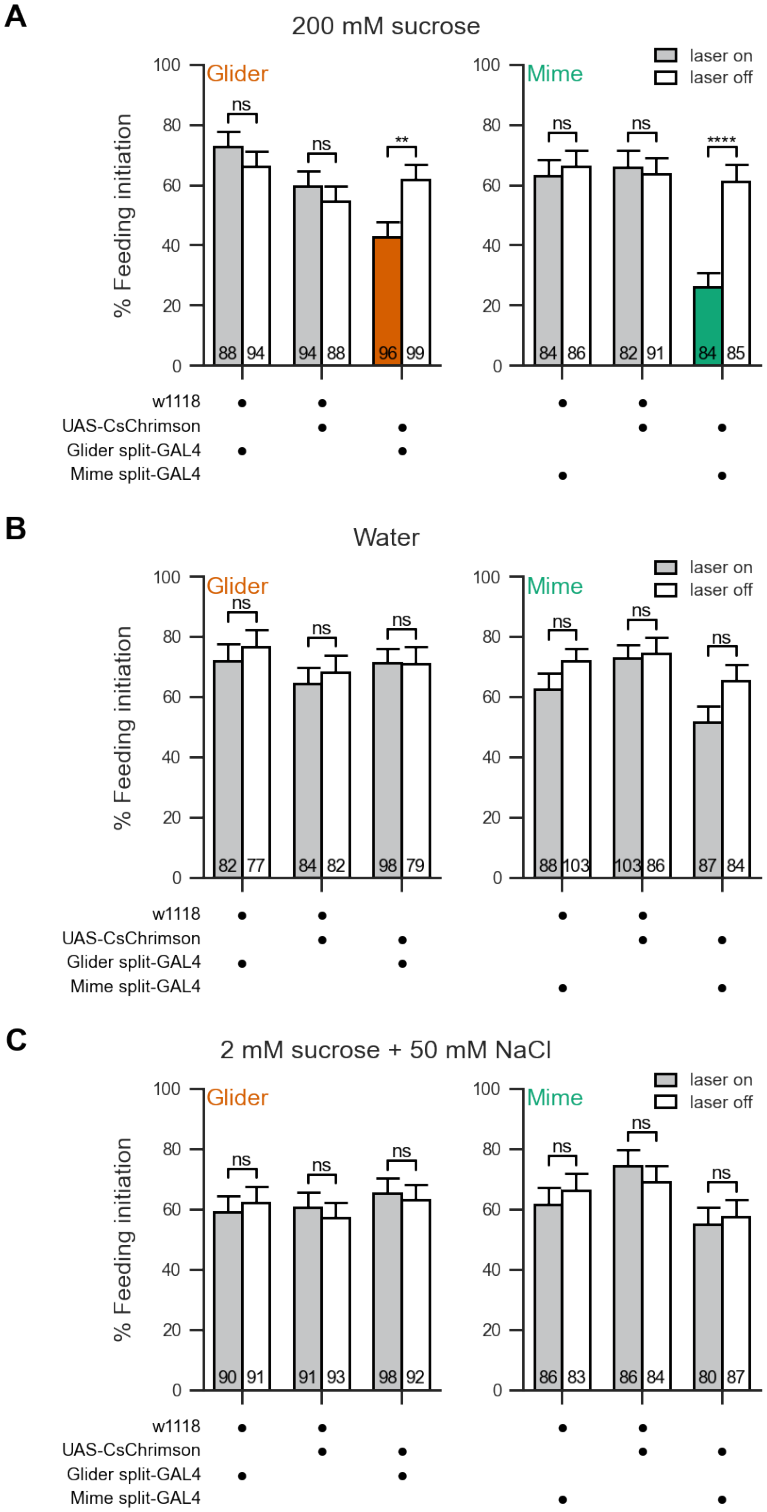
Glider and Mime are sufficient to suppress feeding initiation to sugar but not water or low salt. (A-C) Feeding initiation in response to 200 mM sucrose in fed flies (A), water in thirsty flies (B), or 2 mM sucrose plus 50 mM NaCl in salt-deprived flies (low salt, C). For each condition, the first two sets of bars represent the respective genetic controls, while the third set of bars represents flies expressing UAS-CsChrimson to activate the indicated neurons. Red bars indicate the red laser on condition and grey bars indicate the laser off condition for each genotype. The left and right graphs show the results for activating Glider and Mime neurons, respectively. Activation of Glider or Mime is sufficient to suppress feeding initiation to 200 mM sucrose (A) but not to water (B) or to low salt (C). Black number inside each bar indicates n per condition. Data are presented as mean ± (SEM). Fisher’s Exact Tests, ns p>0.05; *p ≤ 0.05; **p ≤ 0.01; ***p ≤ 0.001; ****p ≤ 0.0001.

### GABAergic Glider is reciprocally connected with aversive GRNs

To investigate the circuit logic by which Glider impacts feeding, we used connectomics to examine the anatomical connectivity of Glider within taste circuits. Previous analysis of the Full Adult Female Brain connectome (FAFB) (Dorkenwald et al., 2024) identified Glider (CB0159) as a neuropil-specific highly reciprocal neuron (Lin et al., 2024). Indeed, the Glider cell type has the second-highest reciprocal degree (143 for the left cell, 135 for the right), defined as the number of reciprocal connections it makes, of all cell types in the gnathal ganglion. Analysis of Glider’s connectivity within the FAFB and a Male Central Nervous System (MCNS) (Berg et al., 2026) connectomes (Glider is GNG016 in MCNS) revealed that Glider’s top inputs and outputs are aversive sensory neurons from across the body, including labellar Ir94e GRNs (LB1e), labellar bitter GRNs (LB1b and LB1c), ascending aversive GRNs from the leg (SA_VTV_1,4,5 in FAFB/LgAG1,3,5 in MCNS), and aversive pharyngeal GRNS (PhG13,14,16) (Fig. 4A and B). Glider’s top outputs also include several interneurons: CB0521/GNG510 and CB2071/GNG406 (Fig. 4A and B). While Glider synapses onto Mime and receives synapses from Mime, Mime is not one of Glider’s top ten inputs or outputs. These findings are consistent with previous analysis of MCNS, which identified Glider as an interneuron that is reciprocally connected with aversive GRNs (Tastekin et al., 2026). This pattern of connectivity identifies Glider as a “zero-order” neuron, that is, a neuron that is both directly upstream and directly downstream of GRNs.

**Figure 4.**
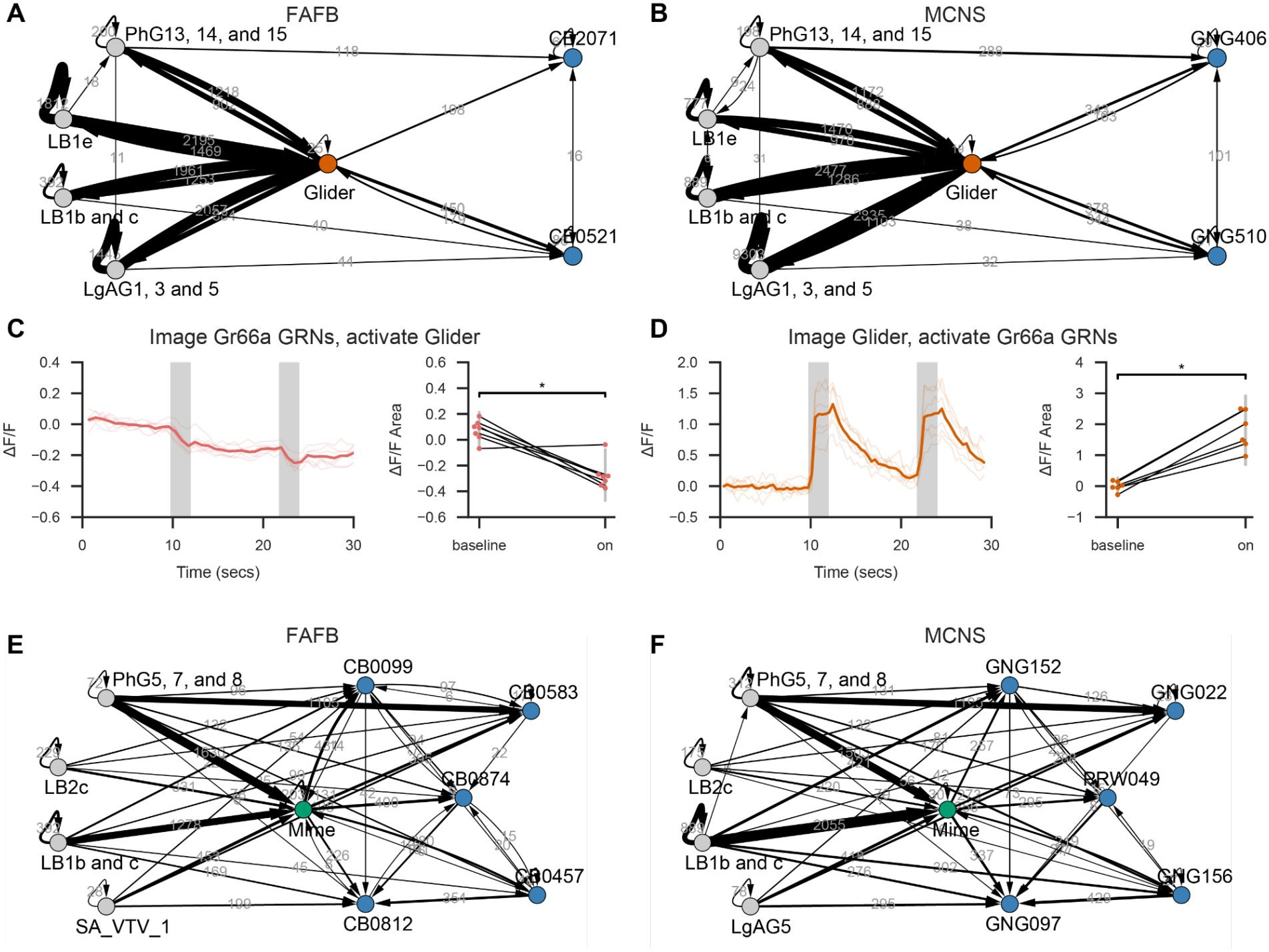
Glider and Mime neurons suppress feeding via distinct circuit mechanisms. (A and B, E and F) Glider’s (red-orange, A and B) or Mime’s (green, E and F) top synaptic inputs and outputs assessed using the FAFB (A and E) and MCNS (B and F) connectomes. Circles indicate cell types while black arrows indicate direct synaptic connections, with the weight of each arrow corresponding to the number of synapses shared. Light grey numbers indicate the exact synapse number for each synaptic connection. Grey circles, sensory neurons; blue circles, interneurons. (C and D) Calcium responses in Gr66a GRNs to optogenetic activation of Glider (C) and in Glider to optogenetic activation of Gr66a GRNs (D). (C and D) Fluorescence traces are shown on the left of the panel (ΔF/F), while ΔF/F area before (‘baseline’) versus during (‘on’) the first stimulation for each trace is shown on the right. Stimulation with 660 nm light is indicated with vertical gray bars. n=6-7 flies per genotype. Two-sided paired Wilcoxon signed-rank test, *p≤0.05.

Like many highly reciprocal neurons, Glider is predicted to be GABAergic (Eckstein et al., 2024; Lin et al., 2024). We verified this prediction using a conditional synaptic vesicle marker strategy (Certel et al., 2022), which demonstrated that Glider expresses *Vgat1* and that Vgat1 puncta decorate its synaptic arbors (Fig. S3A). We therefore asked whether Glider requires GABA to mediate feeding avoidance of bitter tastants. We found that knocking down *Gad1* but not *VGlut1* or *ChAT* specifically in Glider impaired feeding avoidance of sugar-bitter, suggesting that Glider uses GABA as a neurotransmitter (Fig. S3B). We therefore predicted that activation of Glider would inhibit downstream aversive sensory neurons. Consistent with this prediction, acute activation of Glider with Chrimson drove time-locked decreases in bitter GRN calcium levels (Fig. 4C). However, optogenetic activation of bitter GRNs activated Glider (Fig. 4D), providing further evidence that Glider receives excitatory input from these sensory neurons. Thus, Glider is recruited by aversive taste signals while, in turn, inhibiting bitter GRN activity, consistent with a recurrent inhibitory feedback mechanism. Because inhibition of aversive GRNs would be expected to reduce avoidance, these findings suggest that Glider’s function extends beyond simple suppression of aversive GRN output (see Discussion). Along with Glider’s broad aversive response profile and anatomical connectivity, these results demonstrate that Glider participates in a functional reciprocal excitation/inhibition motif with aversive GRNs.

### Mime is a feedforward cholinergic interneuron

How does Mime exert its impact on feeding behavior at the circuit level? Mime neurons were previously annotated as a group of four cell types comprising a total of 8 neurons per hemisphere (CB2355, CB0963, CB1974, and CB1097 in FAFB/GNG453, GNG409, GNG397, and GNG447 in MCNS). Mime’s top inputs are aversive GRNs, including labellar bitter GRNs (LB1b and LB1c), putative labellar Ir94e GRNs (LB2c), ascending leg GRNs (SA_VTV_1/LgAG5), and pharyngeal GRNs (PhG5,7, and 8) (Fig. 4E and F). Though Mime neurons receive direct synaptic input from bitter and LB2c GRNs, they do not synapse back onto these GRNs. Mime’s top downstream outputs instead include SEZ interneurons (CB0099/GNG152, CB0874/PRW049, CB0583/GNG022, CB0457/GNG156, CB0159/GNG016 (Glider), and CB0812/GNG097) (Fig. 4E and F). Thus, our connectomic analysis demonstrates that Mime is a second-order aversive interneuron type that receives aversive gustatory input and passes it on to downstream interneurons in a largely feedforward manner.

Connectome-based modeling predicts that Mime activation inhibits all known third-, fourth-, and fifth-order sugar-responsive interneurons (Jacobs et al., 2024). Despite this, Mime is predicted to be an excitatory neuronal cell type. We tested this prediction using whole mount fluorescence in situ hybridization (FISH) neurotransmitter profiling (Meissner et al., 2019). Consistent with connectome-based automated profiling, *ChAT* mRNA was detected in Mime cell bodies, but *Gad1* and *VGlut1* mRNAs were not (Fig. S3C). In summary, Mime is a cholinergic interneuron that likely exerts its impact on feeding avoidance via acetylcholine release onto downstream interneurons. When taken alongside past modeling predictions, Mime may suppress sugar feeding by activating inhibitory interneurons that impinge on sugar-responsive paths that promote feeding.

### Sugar detection does not impact the magnitude of central bitter responses

Our previous work demonstrates that bitter taste detection inhibits the activity of the appetitive feeding initiation pathway (Shiu et al., 2022). However, whether the reverse occurs remains unknown. Such a phenomenon might prove adaptive when a high-value food source contains relatively little of an aversive compound, particularly in times of scarcity. Indeed, high concentrations of sugar inhibit aversive GRN responses to several different aversive compounds in multiple caterpillar species (Cocco and Glendinning, 2012; Shields and Mitchell, 1995). Further, a recent study in *D. melanogaster* found evidence for unidirectional ephaptic coupling between sugar and bitter labellar GRNs, such that sucrose suppressed bitter-evoked spiking in labellar GRNs (Lee et al., 2025). But whether similar suppression might occur within central circuits remains unclear. Having identified cellular elements of the feeding avoidance pathway, we can now ask whether the activity of the appetitive pathway influences the activity of the central aversive pathway. To investigate this, we activated bitter-sensing Gr66a GRNs, sugar-sensing Gr5a GRNs, or both and assessed calcium responses in Glider and Mime.

Consistent with Glider and Mime’s responses to bitter taste solutions, activation of Gr66a GRNs produced robust calcium increases in both cell types (Fig. 5). However, Glider was weakly excited by the activation of Gr5a GRNs alone (Fig. 5A, C, and E), while Mime was inhibited by Gr5a GRNs, though only at the strongest levels of GRN activation (Fig. 5F). Excitation of Glider by Gr5a GRNs is consistent with our finding that Glider responds weakly to 200 mM sucrose (Fig. 1 E) and suggests that this taste response is specifically driven by engagement of sugar-sensing GRNs. Despite Glider and Mime’s disparate responses to Gr5a GRN activation, the responses of both cell types to Gr66a alone versus coactivation of Gr5a plus Gr66a were not significantly different. Together, these results suggest that appetitive circuit activity has little impact on the responses of these central elements of the aversive circuit to bitter taste detection. However, since both Glider and Mime display weak responses, albeit in opposite directions, to sugar GRN activation alone, it remains possible that the appetitive influence on aversive pathway neurons might influence feeding when particularly appetitive tastants are detected.

**Figure 5.**
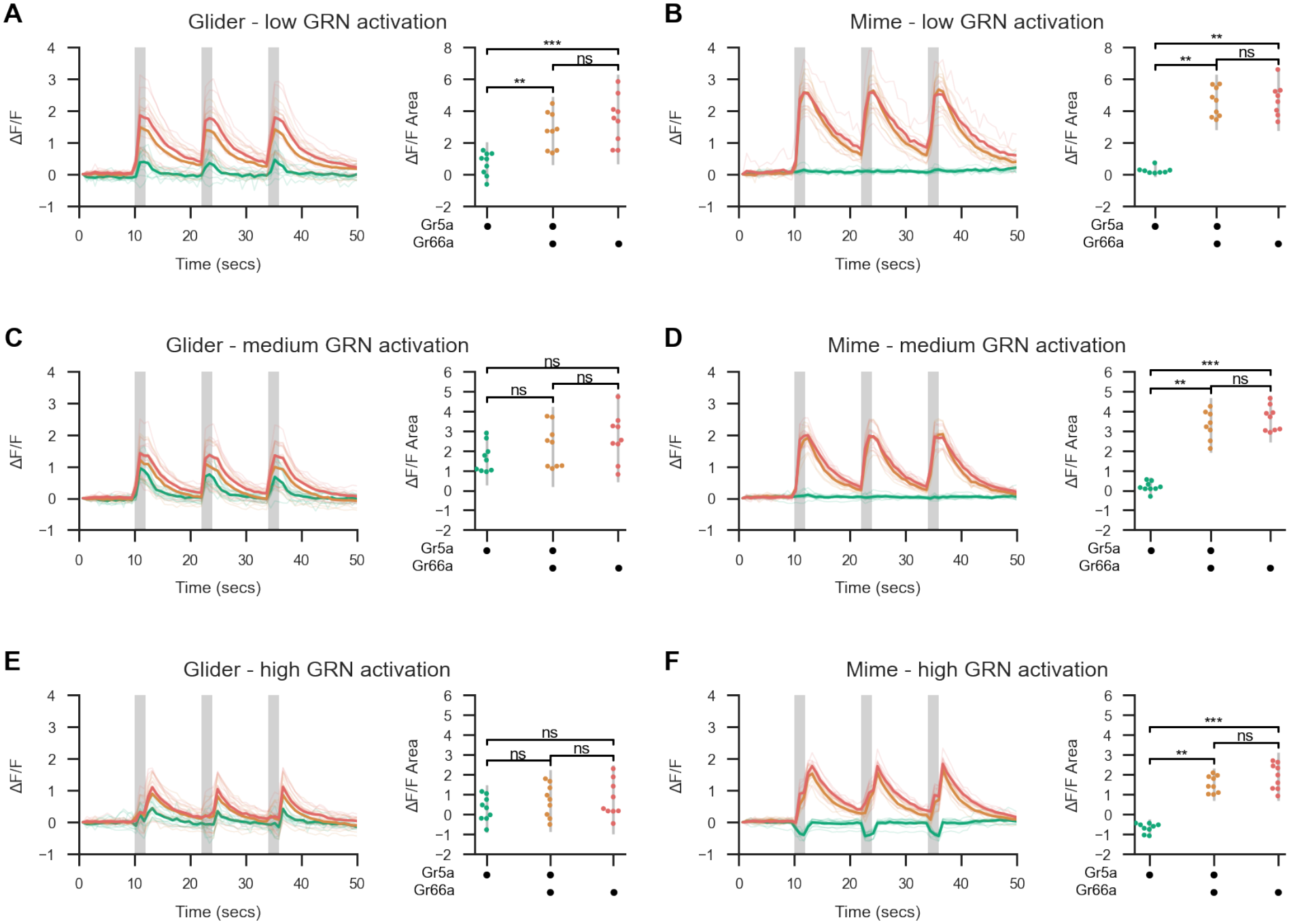
Sweet taste detection does not influence Glider or Mime’s responses to bitter taste detection. Calcium responses of Glider (A, C, E) and Mime (B, D, F) to optogenetic activation of sugar (green, *Gr5a*), sugar plus bitter (maize, *Gr5a* plus *Gr66a*), or bitter (red, *Gr66a*) GRNs in fed flies. For each cell type, Syt::GCaMP7b fluorescence traces are shown on the left of the panel (ΔF/F), while ΔF/F area for each trace is shown on the right. Stimulation with 660 nm light is indicated with vertical grey bars, at low (0.127 μW/mm^2^, A and B), medium (1.2 μW/mm^2^, C and D) and high (12.6 μW/mm^2^, E and F) red light intensities. Kruskal-Wallis test with Dunn’s test using Holm’s correction for multiple comparisons, n=9 flies per genotype, ns p>0.05, *p≤0.05, **p≤0.01, ***p≤0.001.

## Discussion

Though connectome-based modeling predicts that different aversive taste modalities recruit overlapping subsets of neurons, few cellular components of aversive taste circuits have been identified, obscuring our understanding of how they represent tastes and suppress feeding behavior. Previous studies have examined the taste response properties of broad populations of neurons but could not map the observed response profiles to neurons with specific behavioral functions (Harris et al., 2015; Li et al., 2025; Snell et al., 2022). Here, we identified two cell types, Glider and Mime, that are each necessary and sufficient for feeding avoidance of multiple aversive tastants. Glider and Mime respond strongly to overlapping but distinct aversive tastants, and each is required for avoidance of the tastants to which it responds. Connectomic and functional analyses suggest that Glider and Mime are differentially situated within aversive taste circuits and likely operate via different circuit mechanisms: Glider is an inhibitory zero-order neuron that is highly reciprocally connected to aversive GRNs, while Mime is an excitatory second-order neuron that acts via feedforward activation of downstream interneurons.

Identification of Glider and Mime further enabled us to ask whether appetitive taste detection influences aversive circuit responses to aversive tastants. We did not detect this phenomenon at this level of the aversive circuit. Taken together, our results suggest that feeding avoidance circuits have a modular organization that allows tuning of feeding avoidance via recruitment of shared circuit elements in modality-specific combinations.

### Glider and Mime taste response profiles

Glider responds strongly to bitter, glutamate, and high salt, while Mime responds to bitter and glutamate taste solutions. Therefore, each neuron’s response profile predicts its behavioral requirement: while both Glider and Mime are required for bitter and glutamate feeding avoidance, only Glider is needed for high salt avoidance. In keeping with this idea, Glider and Mime each responded to every one of a diverse panel of bitter and glutamate tastants, and we showed that both cell types are required for feeding avoidance of each of these compounds.

Since subsets of bitter GRNs are known to have different response profiles (Weiss et al., 2011), our results point to behavioral convergence of these bitter GRN populations onto a shared set of downstream circuit components in the context of feeding avoidance. The source of Glider and Mime’s bitter responsiveness is clear: direct synaptic input from bitter GRNs originating from across the body. We found that, in agreement with previous studies showing bitter OFF responses in Mime and PPL1 dopaminergic neurons (Devineni et al., 2021; Jacobs et al., 2024), OFF responses generated in bitter GRNs are conveyed to Glider and Mime.

In contrast, the GRN populations that lend glutamate responsiveness to Glider and Mime are less straightforward. Glider and Mime each receive input from different populations of putative glutamate-responsive GRNs: LB1e for Glider versus LB2c for Mime. Though our earlier efforts to type labellar GRNs in FAFB matched these GRNs with Ir94e GRNs based on their morphologies and connectivity with other GRNs (Engert et al., 2022), more recent efforts have separated them based on their downstream synaptic partners (Tastekin et al., 2026). Glider and Mime’s response profiles suggest that both LB1e and LB2c might indeed correspond to glutamate-responsive labellar Ir94e GRNs despite their variant downstream targets.

Surprisingly, Glider also responded weakly to several appetitive taste modalities, including water, sugar, and low salt. The circuit paths that drive these responses remain a mystery as Glider does not receive direct input from water- or sugar-sensing GRNs. Despite this lack of direct innervation, optogenetic activation of sugar-sensing Gr5a GRNs weakly activated Glider, suggesting that responses to sugar tastant stimulation stem from specific activation of GRNs rather than mechanosensory detection of taste solutions or low-level responses of bitter GRNs to appetitive tastants (Jaeger et al., 2018).

Like Glider’s weak responses to appetitive tastants, it is unclear which population of GRNs conveys strong high salt responsiveness to Glider. LB3d GRNs in the MCNS connectome were tentatively mapped to a class of glutamatergic ppk23- and Ir7c-expressing GRNs that are required for high salt avoidance (Jaeger et al., 2018; McDowell et al., 2022). However, Glider does not receive direct synaptic input from LB3d in MCNS, and this GRN population has not been annotated in FAFB. Since glutamate is often thought to be an inhibitory neurotransmitter within the *D. melanogaster* central nervous system (Liu and Wilson, 2013), one possibility is that Glider could receive high salt information indirectly via a disinhibition mechanism in which glutamatergic Ir7c+ GRNs (McDowell et al., 2022) inhibit inhibitory interneurons that are directly upstream of Glider. Alternatively, high salt responding bitter GRNs (Jaeger et al., 2018), which have been shown to be important for high salt avoidance, might convey high salt responsiveness to Glider. This model seems less likely as both Glider and Mime are downstream of the same bitter GRN populations in the connectome, LB1b and LB1c. However, it remains possible that these bitter GRN types have more functional subclasses than are currently known. Future connectome-guided identification and study of interneurons downstream of aversive GRN populations may help to disentangle the mechanisms that lend high salt responsiveness to central circuit elements.

### Modality-specific suppression of feeding initiation

Glider and Mime demonstrate specificity in their ability to suppress ingestion of appetitive substances, as both cell types are sufficient to suppress feeding initiation to sugar in fed flies but not to water in thirsty flies nor salt in salt-deprived flies. These results may reflect either the presence of modality-specific appetitive paths that interact selectively with aversive paths or the ability of strong physiological need to overcome partial activation of the aversive circuit. In keeping with the latter possibility, a previous study did not detect an influence of Mime activation on feeding initiation to sucrose in one-day starved flies (Jacobs et al., 2024). Indeed, physiological need is known to increase the sensitivity of sugar- and water-sensing GRNs to taste detection (Inagaki et al., 2012; Shiu et al., 2022), likely leading to increased activity in downstream appetitive circuits. Thus, activation of individual aversive interneurons (representing only partial aversive pathway activation) might be insufficient to overcome high levels of excitation in the appetitive arm while coordinated activation of the entire aversive arm remains capable of suppressing feeding. Our results support this model, as activation of all Gr66a GRNs remains sufficient to suppress feeding initiation to water in thirsty flies and to low salt in salt-deprived flies. Furthermore, hunger is known to reduce bitter GRN sensitivity to bitter taste detection (Inagaki et al., 2014), but whether the activity of the downstream circuit is similarly attenuated by hunger or influenced by internal states like thirst or salt deprivation remains unclear. Future studies are needed to more completely map cell types within feeding avoidance circuits, reveal how these cell types interact with appetitive circuits, and determine how internal states tune their activity to optimize animal survival.

### Glider module

With its strong reciprocal connections with aversive GRNs, Glider is a highly reciprocal neuron that boasts the second-highest reciprocal degree in the gnathal ganglion neuropil (Lin et al., 2024). Here, we confirmed that, like many highly reciprocal neurons, it is GABAergic based on its expression of Vgat1 and its functional requirement for *Gad1*. Glider synapses onto the aversive GRN axon terminals that provide its strongest inputs and inhibits them, performing presynaptic inhibition via a recurrent inhibition/excitation motif with aversive GRNs. However, Glider’s inhibitory nature seems at odds with its behavioral phenotype: if Glider inhibits aversive GRNs, how does activating Glider suppress feeding? Furthermore, why does Glider silencing impair feeding avoidance of bitter-, glutamate-, and high salt-sugar mixtures? Viewed through the lens of a simple inhibition/excitation dichotomy, Glider’s behavioral phenotypes should be the opposite of what we observe. Thus, it seems clear that Glider’s function goes beyond simple inhibition of aversive GRNs.

We speculate that Glider acts to shape aversive GRN signals, performing gain control and/or normalization in a manner reminiscent of GABAergic local neurons in the fly olfactory system. Elegant theoretical and experimental studies of the fly olfactory system demonstrate that presynaptic inhibition via a recurrent inhibition/excitation motif between Full Local Neurons and Olfactory Receptor Neurons (ORNs) shapes circuit responses at second-order projection neurons (Barth-Maron et al., 2023; Nagel et al., 2015). Full Local Neurons combat synaptic depression to both maintain sensitivity across odor intensities and to sustain second-order responses during long olfactory stimuli (Barth-Maron et al., 2023). We suspect that Glider might perform similar functions in the gustatory system. The ability to detect tastants across orders of magnitude and to maintain sensory sensitivity during long tastant exposures is likely to be critical in the gustatory system, where detection failure can quickly prove fatal. Across taste modalities, other GABAergic interneurons that form recurrent inhibition/excitation motifs with different GRN types can be identified using connectomics. These include previously described interneurons, including Usnea and Billiards (Shiu et al., 2022). Future physiological studies of these recurrent GABAergic gustatory interneurons will reveal how zero-order neurons shape taste circuit responses, and whether neurons like Glider participate in internal state-dependent tuning of feeding behavior.

### Mime module

Downstream of aversive GRNs, cholinergic Mime neurons suppress feeding through feedforward connections with downstream interneurons. Here, we used FISH to experimentally confirm that Mime is cholinergic. A previous study used connectome-based modeling to predict that Mime inhibits all known third- to fifth-order sugar-responsive neurons (Jacobs et al., 2024), raising the question of how an excitatory neuron might accomplish this inhibition. Therefore, we speculate that Mime suppresses feeding by exciting downstream inhibitory neurons that then impinge on appetitive circuit paths. However, excluding Glider, Mime’s top downstream targets include a mix of predicted cholinergic and predicted glutamatergic cell types, suggesting that inhibitory cell types might be both directly downstream of Mime as well as two synapses or more away. Future pathway analysis and functional imaging studies are needed to resolve the question of which downstream cell type or cell types are needed for Mime’s suppression of feeding versus its impact on other behaviors like locomotion. Furthermore, additional studies are needed to determine whether Mime activation can suppress appetitive behaviors beyond feeding initiation and halting on a food patch (Jacobs et al., 2024), such as swallowing and entry of food into the crop.

### Interactions between appetitive and aversive feeding circuit elements

Bitter tastants suppress taste detection and behavioral responses to sugar at the receptor, sensory neuron, and circuit levels (Chu et al., 2014; French et al., 2015; Jeong et al., 2013; Shiu et al., 2022). However, whether appetitive taste detection reciprocally suppresses central aversive circuit activity remained untested prior to this study. Here, we used *in vivo* calcium imaging to ask if coactivation of sugar-sensing GRNs altered aversive interneuron responses to bitter-sensing GRN activity. Intriguingly, Glider neurons were excited by optogenetic activation of sugar GRNs, but these responses were not additive with Glider’s responses to bitter GRN activation. Furthermore, we detected significant inhibition of Mime neurons by high levels of sugar GRN activation. However, this inhibition may be weak as coactivation of sugar GRNs with bitter GRNs was not sufficient to detectably alter the magnitude of Mime responses to bitter GRN activity. Importantly, our use of optogenetic GRN activation bypasses peripheral GRN interactions through which sucrose suppresses bitter-evoked GRN spiking (Lee et al., 2025). Therefore, our results indicate that, for a given level of bitter GRN activity, co-activation of sugar GRNs has no detectable influence on the responses of early central aversive circuits. Consistent with suppression being incomplete, perceptual studies in humans and modeling studies in *D. melanogaster* suggest that while sugar reduces the perception of bitterness, it cannot completely mask intense bitterness (Mennella et al., 2015; Shiu et al., 2024). Nevertheless, inhibitory circuit paths linking sugar GRNs to both Glider and Mime exist in the connectome (notably, via sugar-responsive “Phantom” interneurons (Shiu et al., 2022)), providing a possible central circuit mechanism for sugar inhibition of bitter circuit elements. Whether these paths become functionally relevant when sugar concentrations are high and bitter concentrations are low or during nutrient deprivation remains an open question for future study.

In summary, this study illuminates key circuit-level mechanisms by which aversive taste detection suppresses feeding behavior. Rather than employing strictly segregated neural pathways for each aversive taste modality, central aversive circuits in *D. melanogaster* employ a modular architecture, allowing circuit elements to be flexibly reused to tune the suppression of feeding. These include a zero-order recurrent inhibitory loop acting directly on aversive GRN axon terminals and a feedforward cholinergic path that propagates aversive taste input to deeper circuit layers. Bitter, glutamate, and high salt detection engage overlapping yet distinct subsets of these modules. This flexible recycling of circuit elements provides an efficient strategy for avoiding chemical threats while retaining modality-specific behavioral responses. However, the Glider versus Mime modules likely carry out different circuit functions, highlighting the need for both sensory calibration of the dynamic range of detection and engagement of downstream paths that oppose the action of appetitive circuit paths. Furthermore, though opponent coding mechanisms suppress appetitive responses at the receptor, sensory neuron, and central circuit levels, we did not detect opposing suppression of aversive responses by sweet sensory activation early in aversive paths. Given the similar strategies employed by invertebrates and mammals for encoding taste and suppressing feeding in response to aversive tastants, it is possible that parallel modular design principles may operate within vertebrate brainstem circuits. Ultimately, our study underscores how pairing connectomic modeling with precise genetic tools and functional imaging can be employed to map the cellular architecture of sensorimotor behaviors. Future, expanded mapping of aversive circuit elements and studies of how physiological state signals can modulate the activity of feeding avoidance circuits will be crucial for uncovering how central circuits weigh nutrient acquisition against avoidance of noxious substances.

## Methods

### Fly Husbandry

All behavioral experiments were performed using mated adult female *D. melanogaster* aged 5–7 days post-eclosion. Flies were reared on standard cornmeal–agar–molasses medium at 25°C and 65–70% relative humidity under a 12 hour light:12 hour dark cycle. To induce salt deprivation, flies were transferred to a medium containing 1% agar and 5% sucrose 48 hours before behavioral assays. For optogenetic experiments, flies were reared in darkness on food supplemented with 0.25 mM all-trans-retinal (Sigma-Aldrich, catalogue no. R2500) both before and after eclosion.

### Glider Split-GAL4 Creation

Color depth maximum intensity projection (CDM) masks were generated from the EM-reconstructed skeletons of Glider (CB0159) neurons in the FAFB connectome and used for CDM mask searching (Otsuna et al., 2018). Neuronbridge (Clements et al., 2024) was used to search MCFO (Nern et al., 2015) imagery of the Janelia Research Campus and Vienna Tile GAL4 collections (Meissner et al., 2023) and all drivers that putatively drove expression in Glider were annotated. Available AD and DBD hemidrivers were combined and screened in an all-by-all manner and successful split-GAL4 combinations were identified using immunohistochemistry and confocal imaging. A stable split-GAL4 line was then generated from the cleanest resulting reagent as previously described (Dionne et al., 2018). The hemidrivers used to generate the stable Glider split-GAL4 line are R14B07-p65.AD and VT005006-GAL4.DBD.

### Immunohistochemistry

The brains of female progeny without balancers were dissected and prepared for staining as described (https://www.janelia.org/project-team/flylight/protocols, ‘IHC - Anti-GFP’), substituting the antibodies listed below and eschewing the pre-embedding fixation steps. For visualization of the Glider split-GAL4, males of UAS-CsChrimson-mVenus (attP18);; were crossed to virgin females of the Glider split-GAL4. The following antibodies were used: primary antibodies – chicken anti-GFP (Invitrogen, 1:1000) and mouse anti-nc82 (DSHB, 1:40); secondary antibodies – goat anti-chicken AF488 (Life Technologies, 1:1000) and goat anti-mouse AF647 (Invitrogen, 1:500). Confocal screening images for the Glider split-GAL4 were acquired with a Zeiss LSM 880 NLO AxioExaminer with Airyscan and Coherent Chameleon Vision or Zeiss LSM 780 Laser Scanning Confocal Microscope at the Berkeley Molecular Imaging Center with a Plan-Apochromat 20×/1.0 W objective. Images of the Mime split-GAL4 (SS47275) were acquired by the FlyLight project team at Janelia Research Campus as previously described (Sterne et al., 2021).

For conditional GABAergic synaptic vesicle tagging in Glider, virgin females of; 20XUAS-RSR.S (JK22C), Vgat[RSRT(STOP).9XV5; 20XUAS-RSR.S (JK66B), UAS-mCD8.ChRFP were crossed to males of the Glider split-GAL4 line. The following antibodies were used: primary antibodies – rat anti-mCherry (ThermoFisher, 1:200), rabbit anti-V5 (NOVUS, 1:200), and mouse anti-nc82 (DSHB, 1:40); secondary antibodies – goat anti-rat AF568 (Invitrogen, 1:500), goat anti-rabbit AF488 (Life Technologies, 1:1000) and goat anti-mouse AF647 (Invitrogen, 1:500). Images were acquired using a Leica STELLARIS 5 confocal microscope with a Plan-Apochromat 63x/1.40 NA oil objective at the University of Rochester Center for Advanced Light Microscopy and Nanoscopy (CALMN). Confocal images were processed in Fiji/ImageJ (Schindelin et al., 2012), including maximum intensity projections and brightness/contrast adjustments for visualization. See key resources table for additional information about antibodies used.

### *In vivo* sample preparation for calcium imaging

Mated female flies were prepared for *in vivo* calcium imaging as previously described (Harris et al., 2015). Briefly, flies were group housed and aged for 14-21 days prior to imaging. Flies were allowed free access to food until they were prepared for imaging. Female flies were lightly anesthetized with ice while the neck was slotted into a custom imaging holder. The fly was immobilized by waxing the wings to the underside of the holder and securing the head using UV glue. Once immobilized, the cuticle of the head above the subesophageal zone was dissected away using ultra fine forceps. Next, the esophagus was cut and removed to allow optical access to the SEZ region. A glass coverslip was then inserted into the holder and the sample was bathed with ∼250 mOsm AHL (Wang et al., 2003) and imaged immediately.

### Calcium imaging with taste stimulation

Virgin females of UAS-CD8-tdTomato; 20XUAS-IVS-GCaMP6s(attP5); 20XUAS-IVS-GCaMP6s(VK00005) were crossed to males of either the Glider or Mime split-GAL4 line. Female progeny without balancers were selected for imaging. Two different tastant panels were presented using a blocked design. For the first panel (Fig. 1 E and F), the following taste solutions were presented to each fly: double-distilled water (‘water’), 200 mM sucrose (‘sugar’), 100 mM caffeine (‘bitter’), 1 M NaCl, and 50 mM NaCl. For the second panel (Fig. 1 G and H), the following taste solutions were presented: 10 mM denatonium, 10 mM lobeline, 10 mM quinine, 75 mM caffeine, 25 mM L-canavanine (‘canavanine’), 100 mM MSG, and 5% tryptone. Tastants were presented using a glass capillary held using an electrode holder and mounted to a motorized micromanipulator.

2-photon calcium imaging was performed using a Bruker 2PPlus equipped with resonant scanning, a piezo-driven objective, and a 25x water immersion objective (Leica, NA = 0.95). Image volumes (20 z-sections spaced at 2 µM intervals) were acquired at a rate of 1.3 or 2.6 Hz using a 920 nm Coherent Vision S laser.

### Calcium imaging with optogenetic stimulation

For imaging responses of Glider to activation of bitter GRNs, virgin females of 13XLexAop2-IVS-p10-ChrimsonR-mCherry(attP18); 20XUAS-IVS-jGCaMP7b(attP5); Gr66a-LexA were crossed to males of the Glider split-GAL4. For imaging Gr66a GRN responses to activation of Glider, virgin females of 10XUAS-Syn21-Chrimson88-tdT(attP18),13xLexAop2-Syn21-OpGCaMP6f(attP8);;Gr66a-LexA were crossed to males of the Glider split-GAL4. For sugar and bitter GRN coactivation experiments virgin females of a stock composed of either the Mime or Glider split-GAL4 and 20xUAS-IVS-Syn21-Syt::Op-jGCaMP7b(attP18);; were crossed to males of 13XLexAop2-IVS-p10-ChrimsonR-mCherry(attP18); Gr5a-LexA::VP16(12-1);, 13XLexAop2-IVS-p10-ChrimsonR-mCherry(attP18);Gr5a-LexA::VP16; Gr66a-LexA, or 13XLexAop2-IVS-p10-ChrimsonR-mCherry(attP18);;Gr66a-LexA and female progeny without balancers were selected for imaging.

2-photon imaging was carried out as described above, but widefield 660 nm LED illumination was used to activate Chrimson in place of direct taste stimulation of the proboscis. Two or three two-second continuous light pulses were delivered at ten-second intervals during imaging, and light stimulation was controlled by PrairieView software (Bruker).

### Calcium imaging analysis

Images were analyzed using Fiji/ImageJ, Circuitcatcher, and Python. Z stacks for each imaging timepoint were maximum intensity projected using Fiji/ImageJ before two regions of interest (ROIs) containing signal and background were drawn using Circuitcatcher. Circuitcatcher then was used to calculate the average intensity of each ROI at each timepoint. Python was used to perform background subtraction for each timepoint and calculate the change in fluorescence over time (ΔF/F). The following formula was used to calculate ΔF/F: (F_t_-F_initial_)/F_initial_. F_initial_ was calculated by averaging the mean corrected fluorescent intensity of all frames prior to the onset of the first taste or optogenetic stimulation. The numpy.trapezoid function was then used to approximate the area under the curve during taste stimulation or before or during optogenetic stimulation.

### Behavior with neuronal silencing

For PER assays involving neuronal silencing, flies were anesthetized with CO₂ and immobilized on glass slides using nail polish. Flies were allowed to recover for two hours in a humidified chamber before testing with tastants. For assays assessing water ingestion, flies were instead kept in a desiccated chamber containing Drierite. Neuronal silencing was achieved by expressing RNAi targeting nSyb in the neurons of interest. Before PER assays, flies were water-satiated and then stimulated three times on the proboscis with the test tastant. The number of flies exhibiting a proboscis extension upon the first stimulation was recorded. All experiments were conducted blind to genotype over two to three separate days.

### Behavior with optogenetic activation

For optogenetic activation experiments, the light-gated cation channel CsChrimson was expressed in the neurons of interest and activated using a 635 nm laser. Female flies were reared on standard food supplemented with 0.25 mM all-trans-retinal (Sigma-Aldrich), both before and after eclosion. Flies were anesthetized with CO₂, mounted on glass slides using nail polish, and allowed to recover for two hours at 22°C in a humidified chamber. For water-deprivation experiments, flies were instead kept in a desiccated chamber containing Drierite.

The number of flies exhibiting a proboscis extension upon the first stimulation was recorded. All experiments were performed blind to genotype over two or three days.

### Connectomic Analysis

Analysis of Glider and Mime anatomical connectivity was carried out using the FlyWire “Connectivity” tool (Dorkenwald et al., 2020) and visualized using Cytoscape (Shannon et al., 2003). Reciprocal degree analyses were carried out as previously described (Lin et al., 2024). Visualizations of reconstructed neurons from FAFB were created using FAFBseg (Jefferis, 2026).

### Neurotransmitter validation

To functionally assess the neurotransmitter identity of Glider neurons, we used RNA interference (RNAi) to selectively knock down the expression of genes involved in neurotransmitter synthesis or vesicular loading and evaluated the resulting effects on feeding-related behavioral responses using PER assay. RNAi lines targeting Gad1, *ChAT*, and *VGlut1* mRNA (Perkins et al., 2015) were crossed with the Glider split-GAL4. These genes were selected to assess the potential contribution of GABAergic (*Gad1*), cholinergic (*ChAT*), and glutamatergic (*VGlut1*) signaling, respectively. PER responses were evaluated as previously described.

Fluorescence *in Situ* Hybridization (FISH) was used to assess the presence of *ChAT*, *Gad1*, and *VGlut1* mRNA expression in Mime neurons and was carried out by the FlyLight project team at Janelia Research Campus as previously described (Meissner et al., 2019).

Conditional GABAergic synaptic vesicle tagging was used to assess the presence of Vgat protein in Glider (Certel et al., 2022). Virgin females of; 20XUAS-RSR.S (JK22C), Vgat[RSRT(STOP).9XV5]; 20XUAS-RSR.S (JK66B), UAS-mCD8.ChRFP were crossed to males of the Glider split-GAL4 line. Immunohistochemistry and confocal imaging was used to visualize V5, RFP, and nc82 in whole-mount female brains. See “Immunohistochemistry” section above and key resources table for additional information.

## Quantification and statistical analysis

Statistical analyses were performed in R (R Core Team, 2025) or Python (van Rossum, 1995). For the Proboscis Extension Response (PER) assays, Fisher’s exact test was used to compare the proportion of PER-positive responses among genotypes. Pairwise comparisons between genotypes were performed using pairwise Fisher’s tests as post hoc analyses from the *rstatix* package (Kassambara, 2026). For analysis of calcium imaging with taste stimulation, Quade tests were performed using the PMCMRplus package in R (Pohlert, 2024). Additional statistical analyses of calcium imaging studies were performed in Python using the scipy and scikit-posthocs packages (Terpilowski, 2019; Virtanen et al., 2020).

## Key resources table

| **Reagent type (species) or resource** | **Designation** | **Source or reference** | **Identifiers** | **Additional information** |
|---|---|---|---|---|
| Genetic reagent<br>(*D. melanogaster*) | UAS-CD8-tdTomato;; | (Thistle et al., 2012) |  |  |
| Genetic reagent<br>(*D. melanogaster*) | w[1118]; 20XUAS-IVS-GCaMP6s(attP40); | Bloomington *Drosophila* Stock Center | BL 42746 |  |
| Genetic reagent<br>(*D. melanogaster*) | w[1118];; 20XUAS-IVSGCaMP6s(VK00005) | Bloomington *Drosophila* Stock Center | BL 42749 |  |
| Genetic reagent<br>(*D. melanogaster*) | UAS-nSynaptobrevin RNAi | Bloomington Drosophila Stock Center | BL 31983 |  |
| Genetic reagent<br>(*D. melanogaster*) | UAS-ChAT RNAi | Bloomington Drosophila Stock Center | BL 25856 |  |
| Genetic reagent<br>(*D. melanogaster*) | UAS-Gad1 RNAi | Bloomington Drosophila Stock Center | BL 28079 |  |
| Genetic reagent<br>(*D. melanogaster*) | UAS-VGlut1 RNAi | Bloomington Drosophila Stock Center | BL 27538 |  |
| Genetic reagent<br>(*D. melanogaster*) | w[1118] P{y[+t7.7] w[+mC]=20XUAS-IVS-CsChrimson.mVenus}attP18 | Bloomington Drosophila Stock Center | BL 55134 |  |
| Genetic reagent<br>(*D. melanogaster*) | w[1118]; P{y[+t7.7] w[+mC]=VT005006-GAL4.DBD}attP2 | Bloomington Drosophila Stock Center | BL 72117 | Glider split-GAL4 |
| Genetic reagent<br>(*D. melanogaster*) | w[1118]; P{y[+t7.7] w[+mC]=R14B07-p65.AD}attP40; MKRS/TM6B, Tb[1] | Bloomington Drosophila Stock Center | BL 70545 | Glider split-GAL4 |
| Genetic reagent<br>(*D. melanogaster*) | Mime split-GAL4: R28D10-p65ADZp (attP40); VT044856-ZpGDBD (attP2) | (Sterne et al., 2021) | SS47275 |  |
| Genetic reagent<br>(*D. melanogaster*) | 13XLexAop2-IVS-p10-ChrimsonR-mCherry(attP18);; | Vivek Jayaraman |  |  |
| Genetic reagent<br>(*D. melanogaster*) | ;;Gr66a-LexA | (Thistle et al., 2012) |  |  |
| Genetic reagent<br>(*D. melanogaster*) | ;Gr5a-LexA::VP16(12-1); | (Gordon and Scott, 2009) |  |  |
| Genetic reagent<br>(*D. melanogaster*) | ;20XUAS-IVS-jGCaMP7b(attP5); | Bloomington Stock Center | BL 80907 |  |
| Genetic reagent<br>(*D. melanogaster*) | 20xUAS-IVS-Syn21-Syt::Op-jGCaMP7b(attP18);; | Vivek Jayaraman, Chuntao Dan |  |  |
| Genetic reagent<br>(*D. melanogaster*) | w[*] P{y[+t7.7] w[+mC]=10XUAS-Syn21-Chrimson88-tdT-3.1}attP18 P{y[+t7.7] w[+mC]=13XLexAop2-IVS-Syn21-OpGCaMP6f-p10}su(Hw)attP8 | Bloomington Drosophila Stock Center | BL 605565 |  |
| Genetic reagent<br>(*D. melanogaster*) | y[1] w[*]; P{y[+t7.7] w[+mC]=20XUAS-RSR.S}JK22C TI{TI}Vgat[RSRT(STOP).9XV5]/CyO, P{w[BmC]=Dfd-EYFP.w[BmC]}2; P{y[+t7.7] w[+mC]=20XUAS-RSR.S}JK66B, P{w[+mC]=UAS-mCD8.ChRFP}3 | Bloomington Drosophila Stock Center | BL 94893 |  |
| Antibody | Anti-Brp (nc82)<br>(Mouse monoclonal) | DSHB, University of Iowa, USA | DSHB Cat# nc82, RRID:AB_2314866 | 1:40 |
| Antibody | Anti-GFP<br>(Chicken polyclonal) | Invitrogen | Thermo Fisher Scientific Cat# A10262, RRID:AB_2534023 | 1:1000 |
| Antibody | Anti-dsRed<br>(Rabbit polyclonal) | Takara, Living Colors | Takara Bio Cat# 632496, RRID:AB_10013483 | 1:1000 |
| Antibody | Anti-mCherry<br>(Rat monoclonal) | ThermoFisher | M11217 | 1:200 |
| Antibody | Anti-V5<br>(Rabbit monoclonal) | NOVUS | NBP2-52653 | 1:200 |
| Antibody | Anti-mouse AF647<br>(Goat polyclonal) | Invitrogen | Thermo Fisher Scientific Cat# A-21236, RRID:AB_2535805 | 1:500 |
| Antibody | Anti-chicken AF488<br>(Goat polyclonal) | Life Technologies | Thermo Fisher Scientific Cat# A-11039, RRID:AB_2534096 | 1:1000 |
| Antibody | Anti-rabbit AF568<br>(Goat polyclonal) | Invitrogen | Thermo Fisher Scientific Cat# A-11036, RRID:AB_10563566 | 1:1000 |
| Antibody | Anti-rabbit AF488<br>(Goat polyclonal) | Invitrogen | A-11008 | 1:500 |
| Antibody | Anti-rat AF568<br>(Goat polyclonal) | Invitrogen | A-11077 | 1:500 |
| Chemical compound | All trans-Retinal | MilliporeSigma | Cat# R2500 |  |
| Software, algorithm | Fiji | https://fiji.sc/ | RRID: SCR_002285 |  |
| Software, algorithm | Flywire | Flywire; https://flywire.ai/ | RRID:SCR_019205 |  |
| Software, algorithm | Python | Python Software Foundation; https://www.python.org/downloads/ |  |  |
| Software, algorithm | Adobe Illustrator | Adobe Software; https://www.adobe.com/products/illustrator.html |  |  |
| Software, algorithm | PMCMRplus | https://cran.r-project.org/web/packages/PMCMRplus/index.html |  |  |
| Software, algorithm | Scipy | https://scipy.org/ |  |  |
| Software, algorithm | Scikit posthocs | https://pypi.org/project/scikit-posthocs/ |  |  |
| Software, algorithm | Circuitcatcher | https://github.com/DanBushey/CircuitCatcher |  |  |
| Software, algorithm | CAVE (connectome annotation versioning engine) | https://github.com/seung-lab/CAVEclient/blob/master/FlyWireSynapseTutorial.ipynb; seung-lab, 2021; Buhmann et al., 2021; Eckstein et al., 2020; Heinrich et al., 2018 |  |  |
| Software, algorithm | R Project for Statistical Computing | R Core Team (2025) https://www.R-project.org/. |  |  |
| Software, algorithm | fafbseg | https://fafbseg-py.readthedocs.io/ |  |  |

## Acknowledgements

Confocal imaging experiments were conducted at the CRL Molecular Imaging Center, RRID:SCR_017852, supported by the Helen Wills Neuroscience Institute. We would like to thank Holly Aaron and Luis Alvarez for their microscopy advice and support. We also would like to thank Vivek Jayaraman for sharing pre-publication genetic reagents and Douglas Portman for comments on the manuscript.

---

**Supplementary Figure 1.**
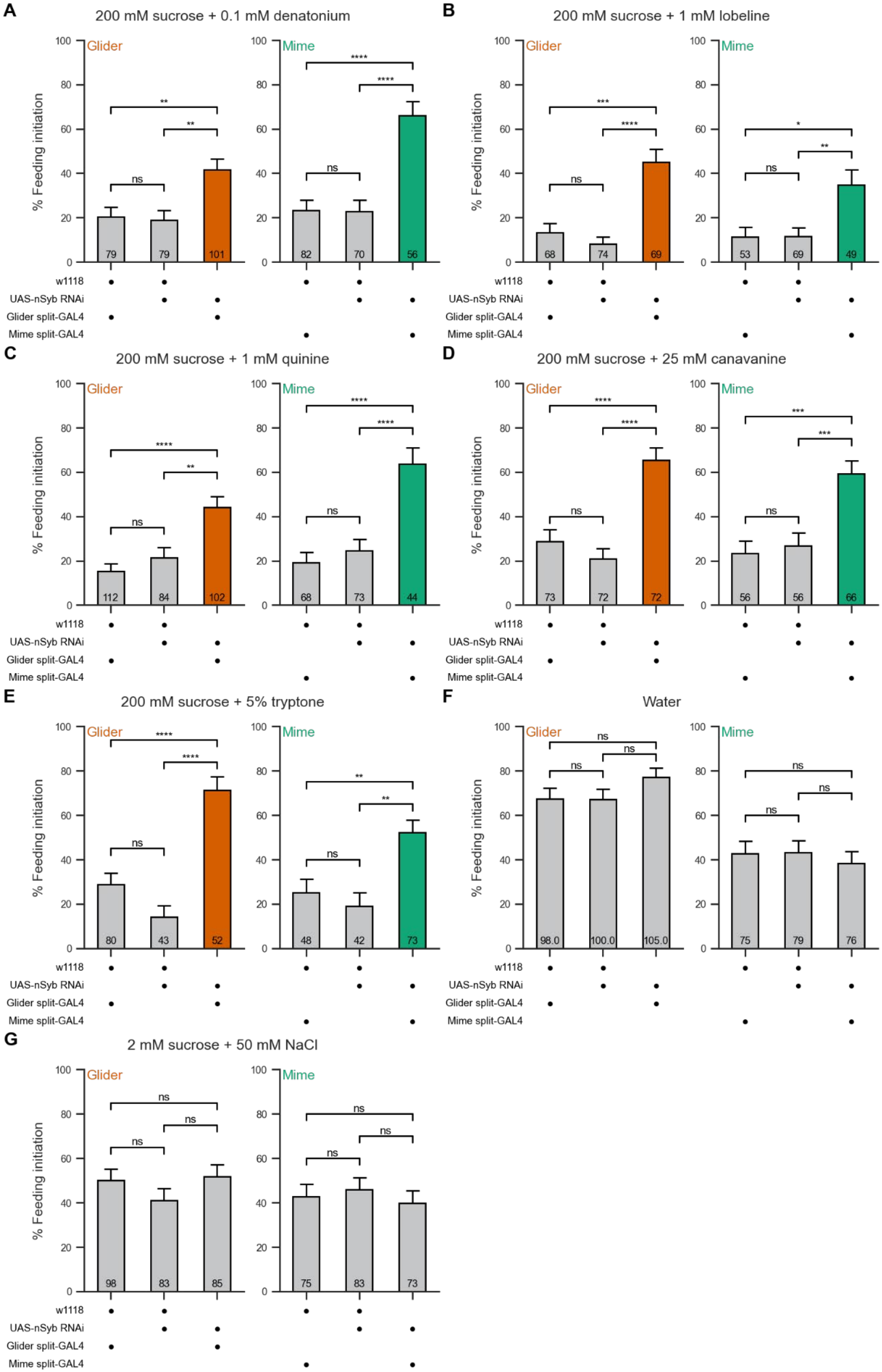
Glider and Mime are required for feeding avoidance of bitter and glutamate tastants. Feeding initiation was assessed using the proboscis extension response (PER) assay in flies presented with 200 mM sucrose supplemented with different aversive compounds. For each condition, the first two bars represent the respective genetic controls, whereas the third bar represents flies expressing UAS-nSyb-RNAi to silence synaptic transmission in the indicated neurons. The left and right graphs show the results of silencing Glider and Mime neurons, respectively. Silencing synaptic transmission in either Glider or Mime neurons impaired feeding avoidance of all five aversive compounds tested: denatonium (A), lobeline (B), quinine (C), canavanine (D), and tryptone (E). In contrast, silencing either neuronal population did not alter rates of feeding initiation in response to water in thirsty flies (F) or low salt in salt-deprived flies (G). Black number inside each bar indicates n per condition. Data are presented as mean ± (SEM). Fisher’s Exact Tests, ns p>0.05; *p ≤ 0.05; **p ≤ 0.01; ***p ≤ 0.001; ****p ≤ 0.0001.

**Supplementary Figure 2.**
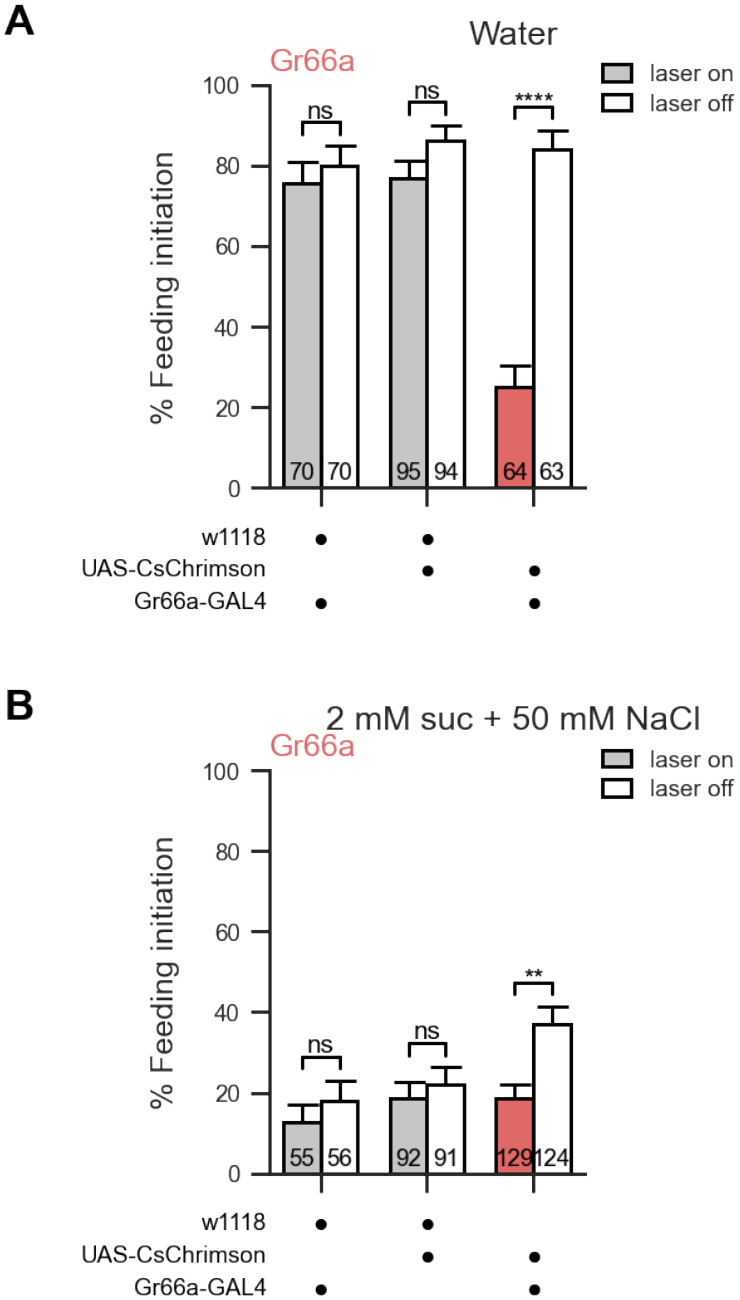
Bitter-sensing Gr66a GRNs are sufficient to suppress feeding initiation to water and low salt. (A and B) Feeding initiation in response to water in thirsty flies (A) or 2 mM sucrose plus 50 mM NaCl in salt-deprived flies (low salt, B). For each condition, the first two sets of bars represent the respective genetic controls, while the third set of bars represents flies expressing UAS-CsChrimson to activate Gr66a-expressing bitter GRNs. Red bars indicate the red laser on condition while grey bars indicate the laser off condition for each genotype. Activation of Gr66a GRNs is sufficient to suppress feeding initiation to water (A) and to low salt (B). Black number inside each bar indicates n per condition. Data are presented as mean ± (SEM). Fisher’s Exact Tests, ns p>0.05; *p ≤ 0.05; **p ≤ 0.01; ***p ≤ 0.001; ****p ≤ 0.0001.

**Supplementary Figure 3.**
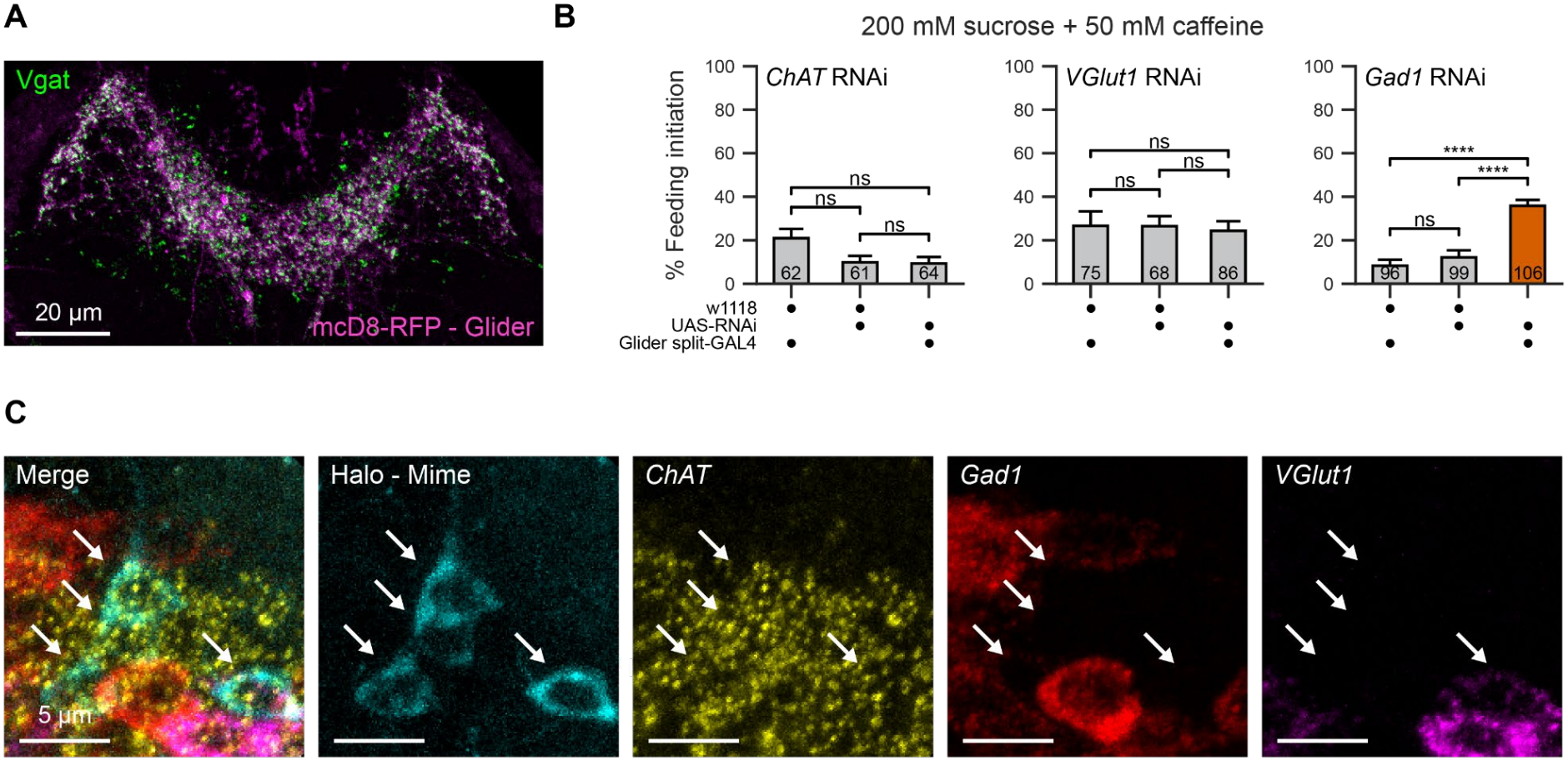
Glider is GABAergic and Mime is cholinergic. (A) Conditional synaptic vesicle tagging of *Vgat* reveals Vgat puncta (green) decorating Glider arbors (fuchsia). Scale bar 20 μm. (B) Feeding initiation was assessed using the proboscis extension response (PER) assay in flies presented with 200 mM sucrose plus 50 mM caffeine. For each condition, the first two bars represent the respective genetic controls, while the third bar represents flies expressing UAS-ChAT RNAi (left), UAS-VGlut RNAi (middle) or UAS-Gad1 RNAi (right). Gad1 knockdown in Glider impairs feeding avoidance of sugar-bitter while ChAT and VGlut knockdown have no detectable effect. Black number inside each bar indicates n per condition. Data are presented as mean ± (SEM). Fisher’s Exact Tests, ns p>0.05; ****p ≤ 0.0001. (C) Fluorescence *in Situ* Hybridization (FISH) images of *ChAT* (yellow), *Gad1* (red), and *vGlut* (fuchsia) mRNA surrounding Mime neuron cell bodies (Halo, cyan). White arrows mark Mime cell bodies across probes, demonstrating that only *ChAT* mRNA is detected in Mime. Scale bar 5 μm.

